# Fatty Acylizer: Combinatorial modeling deciphers fatty acyl patterns underlying lipid profiles

**DOI:** 10.64898/2026.12.04.771382

**Authors:** Janik Kokot, Yvonne Wohlfarter, Nils Hoffmann, Markus Andreas Keller

**Author notes:** Correspondence: Markus A. Keller.

## Abstract

Glycerolipids exhibit extensive structural diversity that is largely driven by the combinatorial incorporation of different fatty acyl side chains. This diversity is particularly pronounced in lipids containing multiple acyl chains, such as cardiolipins (CLs), with numerous isomeric and isobaric molecular species. Resolving these side-chain compositions is essential for understanding lipid metabolism and its specificity but remains challenging.

Here, we developed *Fatty Acylizer*, a combinatorial modeling framework that uses constrained optimization to infer fatty acyl compositions from measured lipid profiles. We validated the approach across six CL datasets covering different cell culture models and tissues from model organisms. The resulting fatty acyl profiles revealed substantial differences in the relative contributions of distinct fatty acyl chains within the same sum-composition species across biological systems. Importantly, these differences could be explained by the underlying fatty acyl availability without requiring additional tissue- or organism-specific enzymatic specificity. Together, indicating that tafazzin, the central CL remodeling enzyme, primarily redistributes available fatty acyl chains rather than determining the CL acyl-chain specificity.

Because *Fatty Acylizer* does not require fragment spectral information, legacy datasets and high-throughput experiments without available MS/MS can be imputed with biologically informative fatty acyl profiles. Moreover, *Fatty Acylizer* is robust to uncertain or incomplete lipidomes, enabling its use as an orthogonal quality-control layer for automated lipid annotations, lipidome coverage in targeted approaches, and quantification plausibility. To facilitate the analysis of lipidomics datasets, we provide Fatty Acylizer both as a user-friendly web server (https://fatty-acylizer.lipid.at) and an open-source Python package ("fatty-acylizer") implementing the underlying mathematical model and fitting procedures.

## Introduction

Glycerolipids are structurally and functionally diverse molecules that form the basis of biological membranes making them integral to cellular functions (Mathiowetz and Olzmann 2024; Huang and Frohman 2009; Pérez-Chacón et al. 2009). Lipids exhibit extensive structural diversity, in part due to variation in their headgroups, which define distinct lipid classes (Liebisch et al., 2020). However, the largest contribution to the structural diversity of any given lipid class results from the selection of attached fatty acyls. Here, the number of theoretically possible lipid species scales combinatorially with *n^k^*, for *k* attached fatty acyls drawn from a pool of *n* available fatty acyls. For classes with more than two side chains, like triacylglycerols (TG, *k* = 3) and cardiolipins (CL, *k* = 4), thousands of distinct lipid molecules may coexist (Keller 2021). The cellular lipid pool comprises diverse essential and non-essential fatty acids (FAs), ranging from endogenously synthesized palmitic (FA 16:0) and oleic acid (FA 18:1), to essential linoleic (FA 18:2) and α-linolenic acid (FA 18:3), and their long-chain derivatives arachidonic (FA 20:4) and docosahexaenoic acid (DHA; FA 22:6). The exact selection of FA side chains in membrane glycerophospholipid regulates membrane properties, including fluidity, curvature, and oxidizability (Vaz et al. 2025).

Glycerolipids are formed by a highly interconnected metabolic network through shared precursors, class interconversions, and continuous fatty acyl side chain remodeling. This interdependence provides metabolic flexibility in response to nutritional availabilities and many other extrinsic factors but complicates the interpretation of disease-associated changes in lipid profiles, even when individual molecular lipid species are resolved. Disorders affecting FA and lipid metabolism typically show a wide range of symptoms across multiple systems and organs (Keller 2021; Meikle et al. 2021; Vaz et al. 2025). A prime example for this is cardiolipins (CLs), a mitochondria dimeric phospholipid class, whose members are remodeled from a "nascent" saturated to a "mature" unsaturated state by the promiscuous transacylase tafazzin. Mature CL is thought to be required to optimally support mitochondrial ATP production, super complex formation and cristae formation (Schlame et al. 2002; Xu et al. 2019; Makowski et al. 2025). In recent years, increased analytical resolution revealed tissue specific CL profiles that are conserved across species. FA supplementation experiments show that CL profiles are highly flexible and adaptable. The high abundance of tetralinoleoyl CL (TLCL, CL (18:2)_4_) found in heart, however, could not be replicated in cell culture with FA 18:2 supplementation alone (Oemer et al. 2022). The origin and rationale of the tissue specificity of CL profiles is still elusive but seems to be biologically important. Failure to remodel CL via tafazzin leads to a breakdown of these conserved CL patterns, and lies at the root of the Barth syndrome, a severe X-linked condition (Barth et al. 1983; Schlame and Ren 2006). Unraveling the activity, specificity, and mechanism of tafazzin remains an ongoing effort to better understand the disease pathology (Xu et al. 2022; Wohlfarter et al. 2024; Senoo et al. 2026).

Reverse-phase liquid chromatography coupled to high-resolution mass spectrometry (LC-HRMS) is a state-of-the-art technology for capturing lipid diversity, where accurate mass, retention time, and MS/MS fragmentation enable lipid identification (Yang and Han 2016). Unambiguous structural annotation is often hindered by isomeric and isobaric lipids, particularly when they are co-eluting and/or low-abundant combined with limited MS/MS coverage (Figure 1). To counteract this, LC reduces sample complexity and provides an additional dimension for lipid identification (Köfeler et al. 2021). Furthermore, specialized fragmentation and derivatization protocols have been developed that provide additional structural information, such as double-bond position, geometry, and hydroxylation (Züllig et al. 2020). Thus, lipidomics captures lipid diversity at different levels of structural resolution, due to trade-offs between lipidome coverage and structural detail. Nevertheless, some structural differences remain inherently indistinguishable by conventional analytical techniques alone, which is also reflected in lipid nomenclature (Liebisch et al. 2020). Complex lipids are usually annotated at "species level", grouping all isobaric features into a single annotation and reporting lipid class, total chain length, and sum of double bonds jointly (i.e. CL 70:4). At the "molecular species level", individual side chain lengths and double bonds are separated by a slash or underscore, indicating unknown (i.e. CL 16:1_18:1_18:1_18:1) or known *sn*-position (i.e. CL 16:1/18:2/18:1/18:1), respectively.

**Figure 1:**
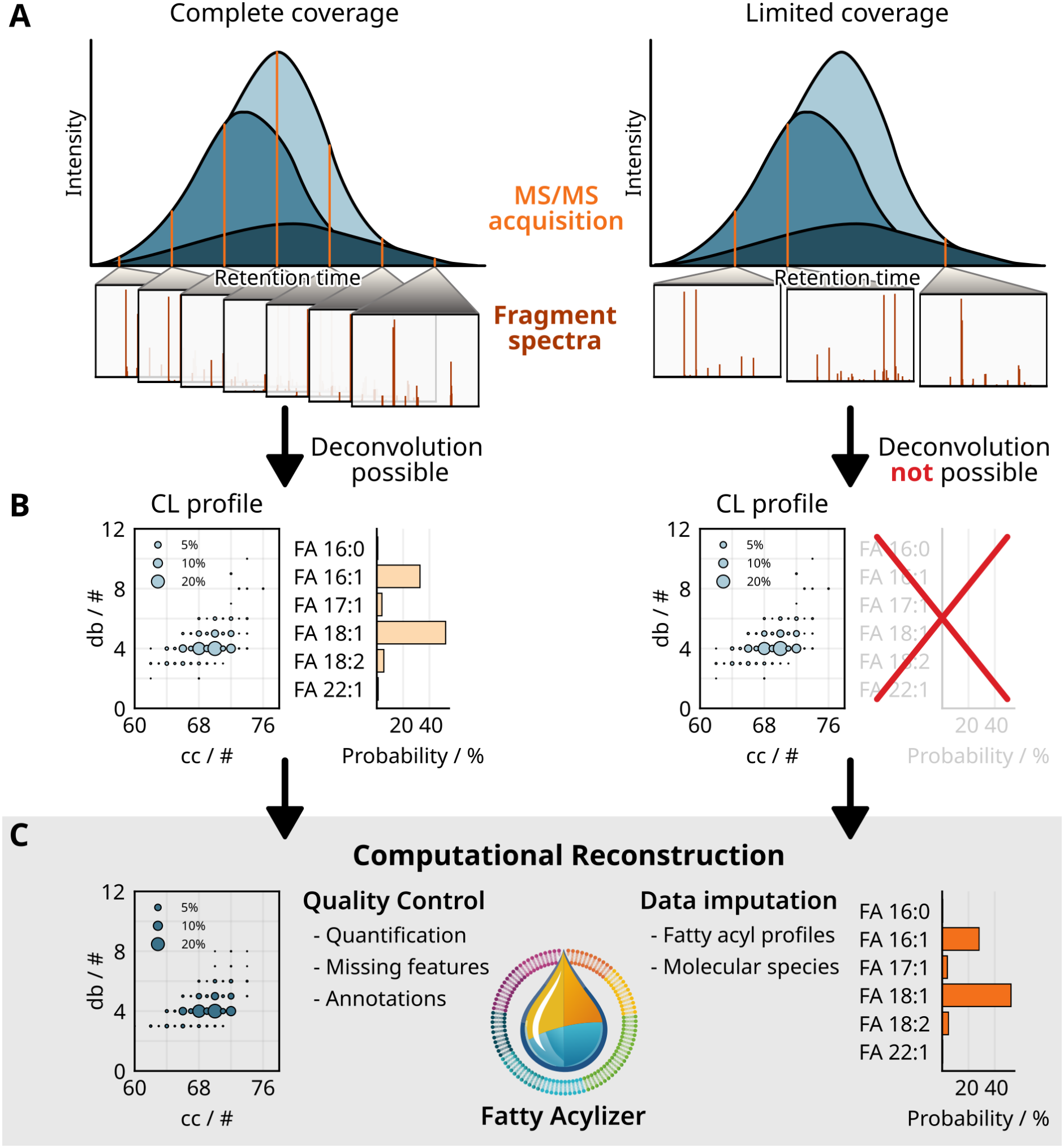
**A** Isobaric and isomeric overlap in LC-HRMS hinder structural resolution in lipidomics experiments. **B** Without sufficient MS/MS coverage, co-eluting isobaric features can no longer be deconvoluted into individual molecular species, losing access to fatty acyl substitution information. Instead, measured features can only be confidently annotated at lipid species level. **C** Fatty Acylizer provides a computational approach to recover fatty acyl profiles underlying lipid species level resolved data sets.

In addition to technical limitations, commonly used analysis software struggle to annotate convoluted fragment spectra. Database guided annotation algorithms match spectra to their closest library entry, favoring the highest abundant analyte while neglecting minor components. Similarly, rule-based annotation algorithms remain limited by spectral overlap and molecular complexity. One approach to counteract such biases toward high abundant lipid species is fitting a linear combination of (theoretical) fragment spectra to the measured spectrum, an approach successfully used to extract fatty acyl profiles from CL fragment spectra (Oemer et al. 2018).

Since lipid species are metabolically interdependent, their underlying fatty acyl patterns help to explain lipid profile changes associated with FA metabolism, pathophysiology, and diet. Resolving such changes requires unambiguous side chain identification and complete lipidome coverage. Traditionally, this has been achieved through lipid class separation followed by saponification and FA analysis (Guihéneuf et al. 2015), a labor-intensive approach that loses information on fatty acyl combinations within individual lipid species.

Inspired by this, we here demonstrate the successful implementation of a fatty acyl imputation method called *Fatty Acylizer*. By exploiting the relationship between lipid species abundances and the likelihood of their constituent FA combinations, this model is able to reconstruct fatty acyl composition, without requiring MS/MS fragment spectra. This imputation brings existing datasets to a common minimum level of structural detail, facilitating integration and metabolic modeling while providing specificity-independent quality control (Figure 1C). *Fatty Acylizer* provides a user-friendly web interface (https://fatty-acylizer.lipid.at/) and is available as an open-source Python package (https://pypi.org/project/fatty-acylizer/).

## Methods

### Mathematical model

Our mathematical model mimics the function of the ATP independent, acyl chain unspecific transacylation between phospho- and lysophospholipids by tafazzin (Schlame et al. 2017). This is achieved by assuming an even distribution of fatty acyls across all molecules of a lipid class, without preferential pairings. In this model, the probability *y* of observing a lipid molecule *c_m_* = (*f*_1_, … , *f_n_*) is equal to the joint probability of its fatty acids *x_fi_*.

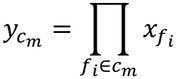

By considering all possible permutations of *n* FAs, for a lipid class with *k* attached fatty acyls, we obtain the theoretical lipid profile from the complete *k*-ary prefix tree of depth *n*, the number of distinct FAs available. Experimentally, molecular species resolution is often not accessible (and in cases where it is available, the here described model is not directly required), therefore we summarize isomeric and isobaric molecules into lipid species, consistent with typical experimental resolutions.

Let *P_l_*(*n*, *k*) be the set of FA permutations *c_m_* that are isobaric to lipid species *l*. The probability of this grouping *y_l_* is the sum of the probabilities of the individual molecular species.

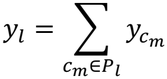

In our model, the probability of a lipid molecule is independent of the order of its fatty acyls, meaning all *sn*-structural isomers are equally probable. This allows us to reduce the computational complexity by only considering all unique FA combinations *C_l_*(*n*, *k*) and weighing each FA combination *c* by its number of permutations *p_c_*.

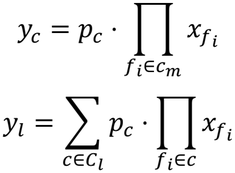

By grouping all molecular species *c* on the sum of FA carbons and double bonds, we effectively obtain a theoretical lipid profile *Y* resolved at species level.

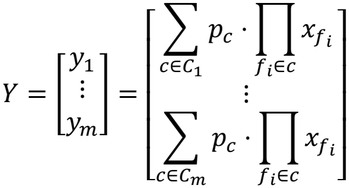

### Reconstructing the fatty acid profile via optimization

The developed mathematical model links FA profile to lipid profile. Inversely, the fatty acyl profile underlying a measured lipid profile can be obtained by fitting the mathematical model to the experimental data. Here, we use the squared error as the basis for the objective function. An additional penalty term ensures that the FA vector remains a valid probability vector.

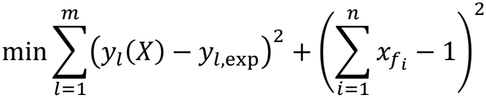

The objective function is minimized using the L-BFGS-B algorithm (Zhu et al. 1997) implemented in SciPy with the elements of the FA profile vector bound to [0,1]. Other distance metrics, such as the compositional Aitchison distance (Aitchison 1986; Ricotta 2021), were unsuitable for optimization as multiple FA probabilities may be zero. Common strategies dealing with zero entries in compositional data analysis led to poor optimization performances and convergences.

The optimization algorithm stops as soon as the absolute or relative change in the objective function during the optimization is lower than the absolute (*ftol*) or relative tolerance (*gtol*), respectively. For validation, we set both tolerance parameters to zero and used equiprobable start FA profiles (Table 1). The impact of tolerance parameters on robustness is discussed below (Figure 4D).

**Table 1:**
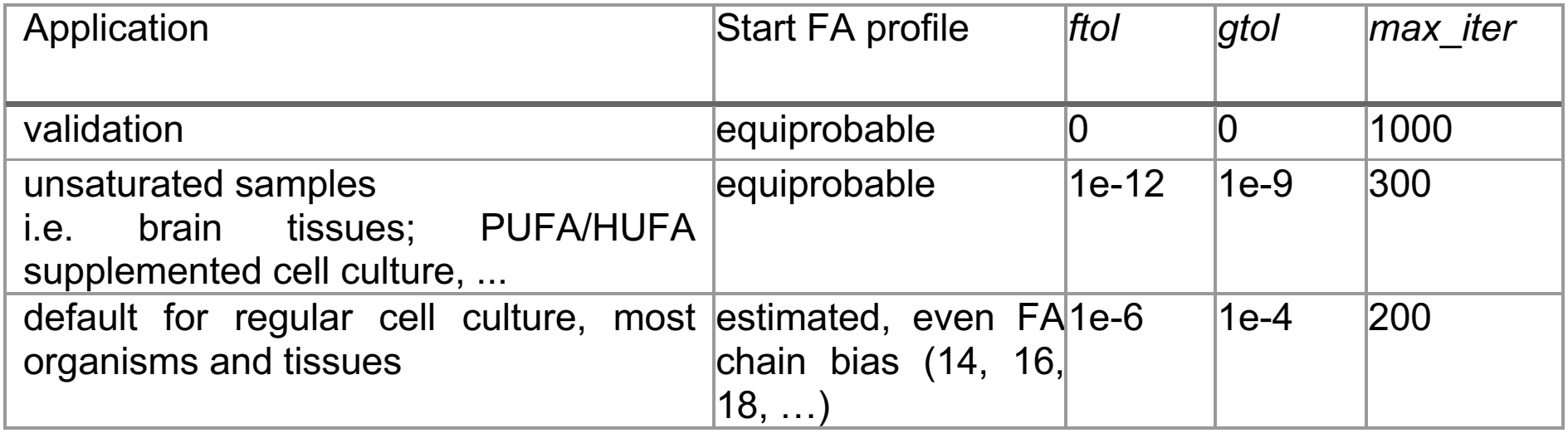
Optimization parameters used for validation, and optimal convergence thresholds to balance computational cost and accuracy.

| Application | Start FA profile | *ftol* | *gtol* | *max_iter* |
|---|---|---|---|---|
| validation | equiprobable | 0 | 0 | 1000 |
| unsaturated samples<br>i.e. brain tissues; PUFA/HUFA supplemented cell culture, ... | equiprobable | 1e-12 | 1e-9 | 300 |
| default for regular cell culture, most organisms and tissues | estimated, even FA chain bias (14, 16, 18, …) | 1e-6 | 1e-4 | 200 |

In addition to the objective function, we define a relative profile error as a metric to evaluate the quality of a fit. The relative profile is the Euclidean distance between two vectors, scaled by the maximum possible error between two compositions.

### Sensitivity analysis

To investigate the influence of deviations of the measured lipid profile on the fatty acyl profile reconstruction we generated 10000 synthetic lipid profiles with simulated relative variations (CV) of 3,5,10, and 15 The measured raw area for each lipid was multiplied by Gaussian noise drawn from a normal distribution with mean *μ* = 1 and standard deviation matching the desired CV. The corresponding fatty acyl profile of each generated lipid profile was used as input for the fatty acyl profile reconstruction.

### MCMC simulation

We used Monte-Carlo Markov Chains (MCMC) to explore the parameter space of the mathematical model for challenging systems. A standard log-likelihood function was used for the MCMC with an estimated error of the data of *y*_err_ = 5%.

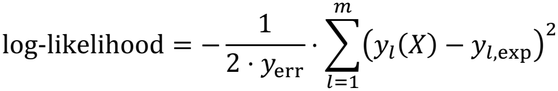

In total *n* = 20 FAs, bounded to [0,1], were used as parameters and a total of 100 walkers were initialized in a regular grid in this parameter space. The initial 200 steps were discarded as “burn-in”, and a total of 1,000,000 production steps were calculated using emcee (Foreman-Mackey et al. 2013).

### Barycentric projection

To illustrate the fatty acyl profile landscape of one individual sample we select the five most important FAs to sample a fine grid. For each FA we take a grid with a spacing of 0.5% and sample compositions, i.e. random probabilities for the remaining four FAs. The number of sampled compositions for each grid point is scaled based on the fixed FAs probability to balance sampling efficiency and computational effort. At high fixed probabilities, the randomly drawn FAs have less impact on the overall composition, and compositions sampled at low fixed probabilities are covered when sampling compositions on grid points with another FA probability kept constant.

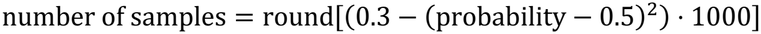

The objective function defined for the optimization is evaluated for each composition. Using a barycentric projection, the compositional grid is projected onto a pentagon with the color of each hex-bin encoding the average objective function value for compositions within the bin. Contrary to ternary plots, a point within this projection is not unique and the obtained projection depends on the order of the grid coordinates.

### Used data sets

We investigated the accuracy of Fatty Acylizer using published CL data sets that include accompanying FA profiles which have been extracted from the fragment spectra using a structural modeling algorithm (Oemer et al. 2018). The samples in the data sets cover standard cell culture cell lines (data set D1 (Oemer et al. 2018)), knockout cell lines (data set D2 (Oemer et al. 2022)), cells supplemented with fatty acids (data set D2, D4 (Oemer et al. 2020), D5 (Oemer et al. 2021)), and tissues of model organisms (data set D3 (Oemer et al. 2022), D6 (Oemer et al. 2020)). The used data sets and samples are summarized in SI Table 1.

### *Fatty Acylizer* web server

We provide our model also as the *Fatty Acylizer* web interface, enabling other researchers to quickly reconstruct unresolved fatty acyl information of lipid profiles. A provided dataset identifier and access code allows to re-access the analysis, enabling collaborative fatty acyl profile reconstruction while ensuring data privacy.

#### Input

*Fatty Acylizer* expects analyzed lipid profiles in tabular format, supporting mzTab-M (Hoffmann et al. 2019), CSV, and EXCEL spreadsheets as input. The lipid nomenclature is parsed using PyGoslin (Kopczynski et al. 2022, 2020) at the lipid species level. Features annotated at a higher structural level are scaled and combined at species level. *Fatty Acylizer* supports datasets containing multiple lipid classes, however, each lipid class is normalized and fitted individually. Several predefined FA sets covering a wide range of biological domains are provided and can be adapted by users.

#### Optimization parameters

By default, *Fatty Acylizer* estimates a reasonable start FA profile from the provided lipid profile and uses convergence parameters that balance accuracy and computational costs (summarized in Table 1). Several predefined convergence criteria combinations can be chosen and adapted individually. For most applications, the default settings ensure robust and fast optimizations.

#### Results page

The results page provides multiple interactive visualizations which help users to critically evaluate the quality of the modeled fatty acyl and lipid profiles for each optimization. The final reconstructed fatty acyl profile is shown as a bar chart (Figure 6A) and the FA profiles at each optimization step is depicted in the optimization history chart (Figure 6B), which can help detect potential premature termination of optimizations. Ideally, the probabilities do not change drastically in the last few iterations, and usually only few (*n* ≤ 5) fatty acyls are highly probable. To judge the quality of the fit both the experimental and modeled lipid profile are shown as bubble-plots (Figure 6C, D) with the carbon chain length, number of double bonds and probability encoded as *x*-, *y*-coordinate, and area of a bubble, respectively. The difference between these measured and modeled lipid profile is depicted equivalently in Figure 6G. After fitting, the combinatorial model is used to predict molecular species from the reconstructed fatty acyl profile. From this molecular species level resolved lipid profile, the contribution of single FAs on the lipid profile (Figure 6E) and molecular species sub-composition of a lipid species can be calculated (Figure 6F).

All visualizations and their underlying raw data can be downloaded from the web server, including a summary report in mzTab-M format. With the automatically generated dataset ID and access code, the analysis results can be re-accessed and shared with collaborators.

#### Technical description of the web server

The web server uses a JavaScript front-end, using React 18.3.1, d3 7.9.0 and bootstrap 5.3.2, and a FastAPI back-end running on Python 3.12.8. The input and output data is handled using an in-house mzTab-M parsing and serialization package, which is currently under development. PyGoslin (Kopczynski et al. 2022, 2020) is used to parse the lipid names robustly into lipid class, sum of FA carbons and double bond count.

The mathematical model and the optimization routine is provided as a Python package on PyPi (https://pypi.org/project/fatty-acylizer/) and hosted on GitHub (https://github.com/Biochemical-Genetics/Fatty-Acylizer), allowing researchers to run batch optimizations locally with more control over the optimization parameters, optimization algorithm, objective function, and/or mathematical model implementation, as well as participate in further development of the mathematical model.

## Results

### Constructing a mathematical model for the bioinformatic saponification of lipidomic datasets

The *Fatty Acylizer* model builds on the principle that, under stochastic fatty acid (FA) assembly, lipid species profiles can be predicted combinatorially from their underlying FA composition (Figure 2A). Conversely, this composition can be inferred from experimentally measured lipid profiles by minimizing the distance between modeled and observed species abundances. Combinatorial lipid profiles are particularly evident in cardiolipin (CL), whose molecular species are also especially challenging to annotate analytically. This study therefore focuses primarily on CL, although the *Fatty Acylizer* framework is mathematically applicable to TG and other lipid classes as well (see below).

**Figure 2:**
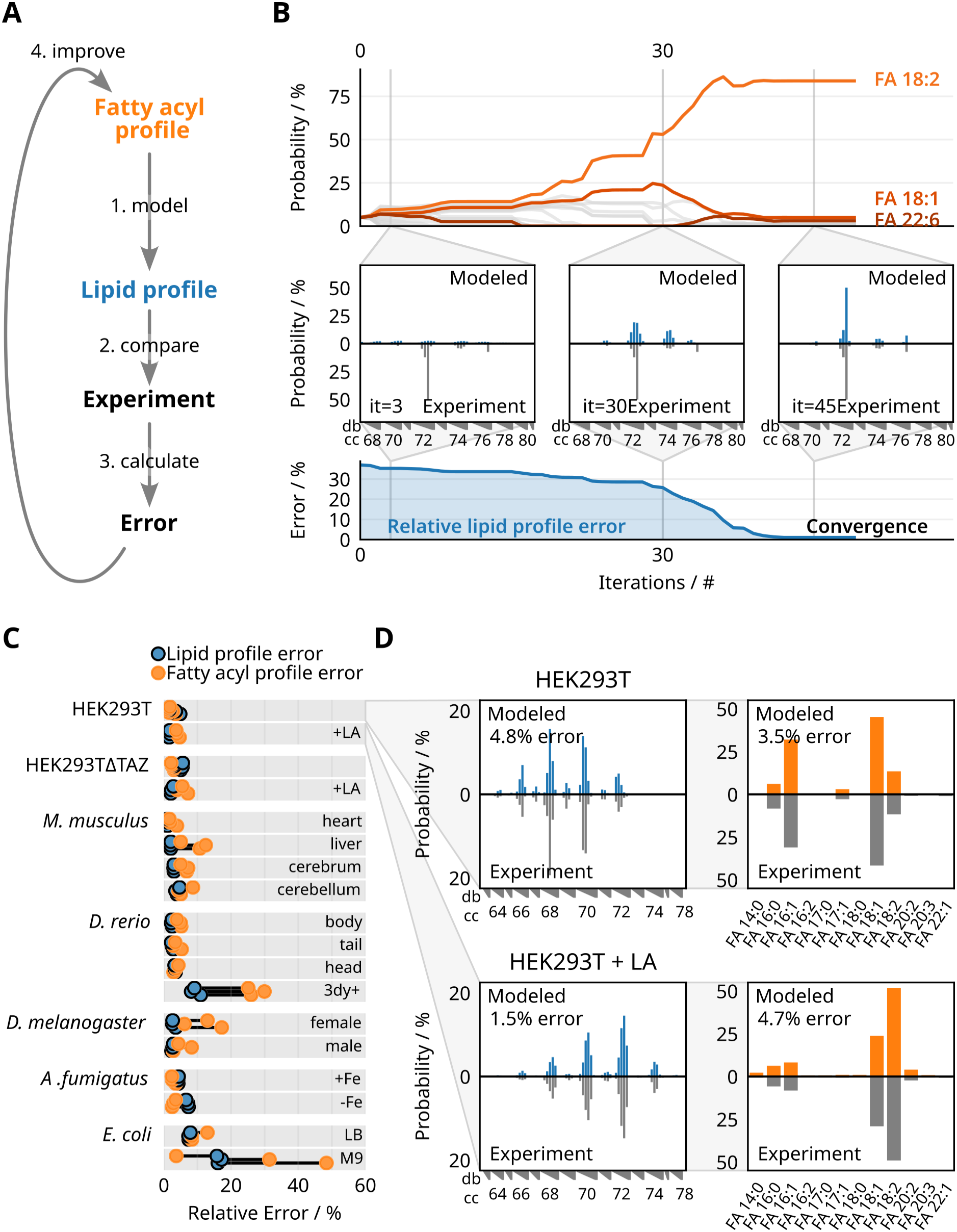
**A** Fatty acyl profiles underlying lipid profiles can be reconstructed using constrained optimization. A fatty acyl profile estimate is used to model a CL profile (1), which is compared to experimental data (2). While the error/objective function improved by more than a defined threshold (3), the fatty acyl profile is updated based on the gradient of the objective function (4). **B** Relative error, modeled CL profiles and fatty acyl profiles during fitting of the combinatorial lipid model to experimental data. **C** Relative lipid (blue) and fatty acyl (orange) profile error for selected validation examples covering cell culture experiments and model organisms. **D** Modeled lipid and reconstructed fatty acyl profiles for HEK without and with supplemented FA 18:2 match well to validation data (gray).

As the starting point for the constrained optimization, an uninformative, equiprobable FA profile is used to generate a modeled lipid profile. The fit between modeled and experimental lipid profiles is assessed using the objective function ( 1 ). While the fit improves, i.e. the objective function decreases by more than a predefined convergence threshold, the FA profile is iteratively updated based on the gradient of the objective function (Figure 2B). To report the final quality of the lipid profile fit, a relative profile error is defined as the Euclidean distance between two probability vectors scaled by their maximal possible distance (*d*([0,1], [1, 0]) =√2). We optimized the algorithm’s formulation, convergence criteria, and start profile selection (shown below) to ensure computationally robust and efficient fatty acyl profile reconstruction for CLs, despite the high dimensionality of the data ("curse of dimensionality") arising from the combinatorial complexity of lipid molecules ("combinatorial explosion").

### Technical validation of fatty acyl profile reconstruction by *Fatty Acylizer*

To assess the applicability, technical performance, and accuracy of the *Fatty Acylizer* framework, we applied it to six CL datasets for which well-resolved fatty acyl side-chain profiles were available (see Methods for dataset descriptions; SI Table 1). Fatty Acylizer was used to reconstruct fatty acyl profiles for all six datasets using the parameters specified in Table 1. For this technical evaluation, no further sample type specific parameter optimization was performed, except for the selection of realistic FA side chain sets. Modeled and experimentally measured FA side-chain profiles were compared using the ***relative fatty acid profile error***. A similar approach was used to compare the experimentally measured CL profiles with CL profiles stochastically modeled from the fitted FA profiles, yielding a ***relative lipid profile error*** (Figure 2C):

• We first used *Fatty Acylizer* to solve fatty acyl profiles from dataset D1, which comprises 18 mammalian cell lines commonly used in cell culture experiments. Here, all fatty acyl profiles were reliably reconstructed, with a median relative fatty acyl profile error of as low as 4%, well within the range of technical and biological variation in the original analytical dataset.

• Next, we evaluated FA-supplemented wild-type and tafazzin-knockout HEK cells in dataset D2. Fatty Acylizer reconstructed their fatty acyl profiles with a median relative lipid and fatty acyl error of 3% for both cell lines across supplementation. Notably, the reconstruction of linolenic acid-supplemented cells (FA 18:3) was sensitive to the start FA profile selection (discussed below). Briefly, when using a start FA profile estimation to reduce computational costs, the optimization could converge to a local minimum incorporating mostly FA 18:2, instead of a combination of FA 18:1 and FA 18:3 (SI Figure 6).

• *Fatty Acylizer* was also benchmarked on diverse lipid profiles from model organisms and tissues in datasets D3 and D6. Here, most fatty acyl profiles were successfully reconstructed, with median relative errors of 5% for both D3 and for the *Mus musculus* tissues in D6. These results support the applicability of the approach across mice, zebrafish, fruit flies, fungi (*A. fumigatus* and *S. cerevisiae*), and several bacterial strains, spanning different tissues, sexes, growth phases, and growth conditions.

Several samples nevertheless revealed limitations of the approach. The bioinformatic reconstruction was less accurate for three-day-old *D. rerio*, where samples were comprised of mixtures of developing tissues, and their aggregate CL profiles may therefore reflect the superposition of distinct tissue-specific profiles that cannot be adequately represented by a single stochastic model. Bacterial samples can potentially pose a reconstruction challenge (strain and growth condition dependent), because fatty acids that are difficult to distinguish increase the ambiguity between alternative FA profiles yielding similar CL profiles. For *D. melanogaster*, accurate lipid profile fits contrasted with high fatty acyl profile errors. Here, a limited CL diversity, with FA 16:1 and FA 18:2 accounting for up to 90% of acyl chains, increased the relative fatty acyl profile error, as will be discussed below.

### Fatty acyl profiles reconstructed with Fatty Acylizer capture known biological signatures

To assess the biological validity of *Fatty Acylizer*, we examined whether reconstructed fatty acyl profiles reproduce known biological patterns (Figure 2C). Cultured cell lines showed convergence towards a shared cell-culture-associated CL and FA composition, as described in (Oemer et al. 2021; Symons et al. 2021). Following FA supplementation, the supplied FA was enriched in the modeled profiles (Figure 2D). The reconstructed profiles also captured the reduced CL unsaturation characteristic of tafazzin-deficiency in Barth syndrome, reflecting a loss of unsaturated fatty acyl chains (Schlame et al. 2002; Oemer et al. 2018), an effect that was modulated, but not alleviated in different lipid environments (Oemer et al. 2022).

Furthermore, the reconstructions also preserved characteristic tissue signatures: heart profiles were dominated by FA 18:2, whereas brain profiles were dominated by other PUFAs (Oemer et al. 2020). Reconstructed brain FA profiles were closely related across mammalian species (Cheng et al. 2008). Finally, the *Fatty Acylizer*-reconstructed yeast fatty acyl profiles also captured the previously described increase in highly unsaturated acyl chains during the diauxic shift towards stationary phase (Oemer et al. 2018; Xu et al. 2021). Together, these observations show that *Fatty Acylizer* recovers biologically meaningful variation across experimental conditions, tissues, species, and growth phases.

### Reconstructing molecular lipid profiles reveals insights beyond FA composition

Fitting a mathematical model, enables predicting molecular species through its underlying mechanistic assumptions. In contrast to saponification experiments, which provide compositional data without mechanistic linkage, this approach integrates experimental observation with model-driven predictions. We applied this method to compare the CL molecular species composition across mouse tissues, revealing tissue-specific differences in sub-composition. For example, while TLCL is predicted to be the dominant component of mouse heart CL 72:8 (Figure 3A), it is nearly absent in the cerebrum, in which CL 72:8 consists of a range of distinct molecular species (Figure 3B). To compare the optimization landscapes between these two tissues, the objective function was evaluated on a compositional FA grid and projected into two dimensions using barycentric coordinates, along with the optimization trajectory. In heart tissue, the landscape reveals that alternative combinations of FA 18:1 and FA 18:3 (instead of 2x FA 18:2) also form a minimum. Consequently, the optimization algorithm may converge to such alternative solutions when initialized with suboptimal starting FA profiles (Figure 4A). By incorporating domain knowledge to guide FA profile initiation, the optimization robustness can be enhanced and the number of iterations required for convergence reduced (see below). In cerebrum, the optimization landscape is comparatively flat, increasing the likelihood of premature termination if the convergence thresholds are insufficiently strict (Figure 4B).

**Figure 3:**
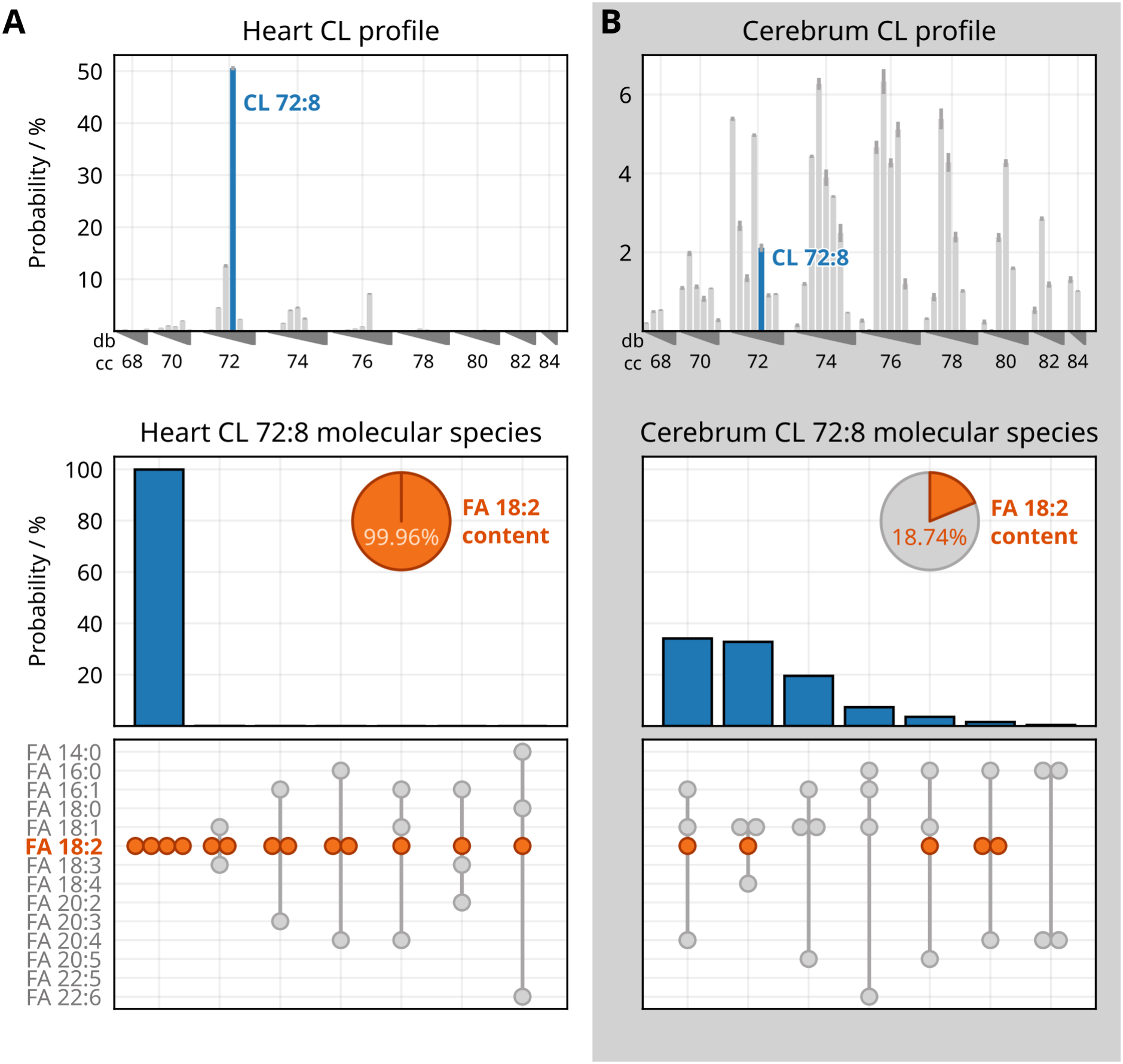
Fatty Acylizer enables insight beyond fatty acyl profiles. Modeled lipid profile of Mus musculus **A** heart and **B** cerebrum tissue with highlighted CL 72:8. Molecular lipid species prediction reveals differential CL 72:8 sub-composition and FA 18:2 content. Heart CL 72:8 is dominated by TLCL whereas cerebrum contains almost no TLCL.

**Figure 4:**
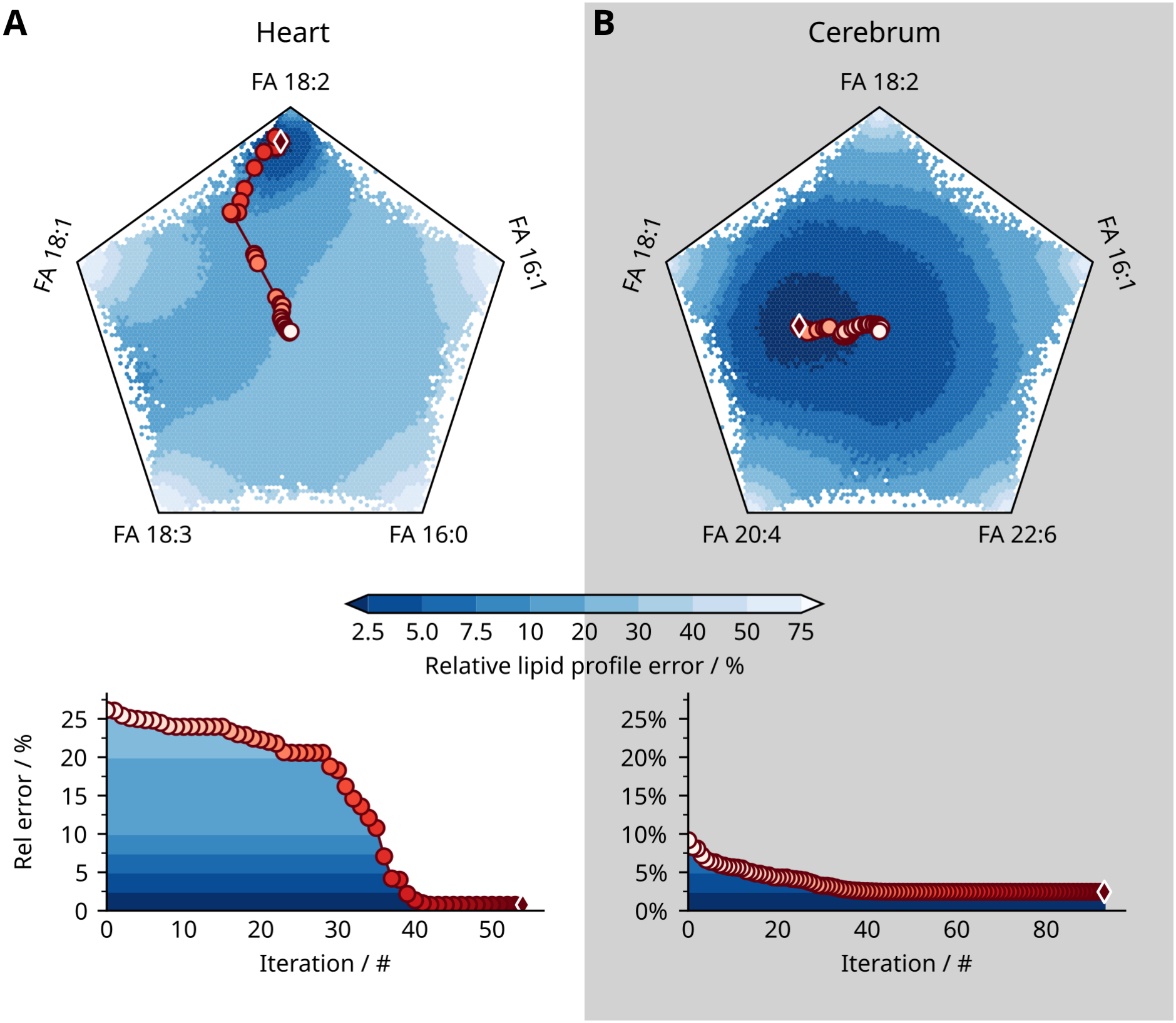
**A** The lipid optimization landscape of mouse heart tissue is dominated by FA 18:2. Alternative combinations of FA 18:1 and FA 18:3 also form a minimum, which may be obtained during optimization if suboptimal start fatty acyl profiles are used. **B** The lipid landscape of mouse cerebrum is relatively flat and requires stringent convergence thresholds to avoid premature termination.

### Robustness of Fatty Acylizer

We investigated the robustness of Fatty Acylizer to expected technical variability and incomplete input data. By masking features prior to model fitting, we assessed the importance of individual CL lipid species for the fatty acyl profile reconstruction.

The relative lipid profile error remained below 10% compared to the unmasked profile when masking either the 20% least abundant lipid species or a single species accounting for up to 20% of total lipid abundance (Figure 5A). Similarly, reconstructed fatty acyl profiles remained reliable with different minor lipid species absent. Nonetheless, the quality of the experimental data should be critically reassessed before trusting reconstructed fatty acyl profiles if major modeled lipid species are deviating or missing in the experimental data. Technical variation affects the reconstructed fatty acyl profiles to a varying degree. In the case of *D. melanogaster*, where up to 90% of side chains are either FA 16:1 or FA 18:2, technical variation shifts the mathematically optimal ratio of the two fatty acyl chains substantially (Figure 5B). For other, more diverse, CL profiles technical variation generally had a lower impact on the reconstructed fatty acyl profile (SI Figure 3). We could trace back the high deviation of measured to reconstructed fatty acyl profiles in P. putida to a bimodal fatty acyl profile optimum using MCMC (SI Figure 4). Here, two different fatty acyl profiles are similarly suited to explain the observed CL profile.

**Figure 5:**
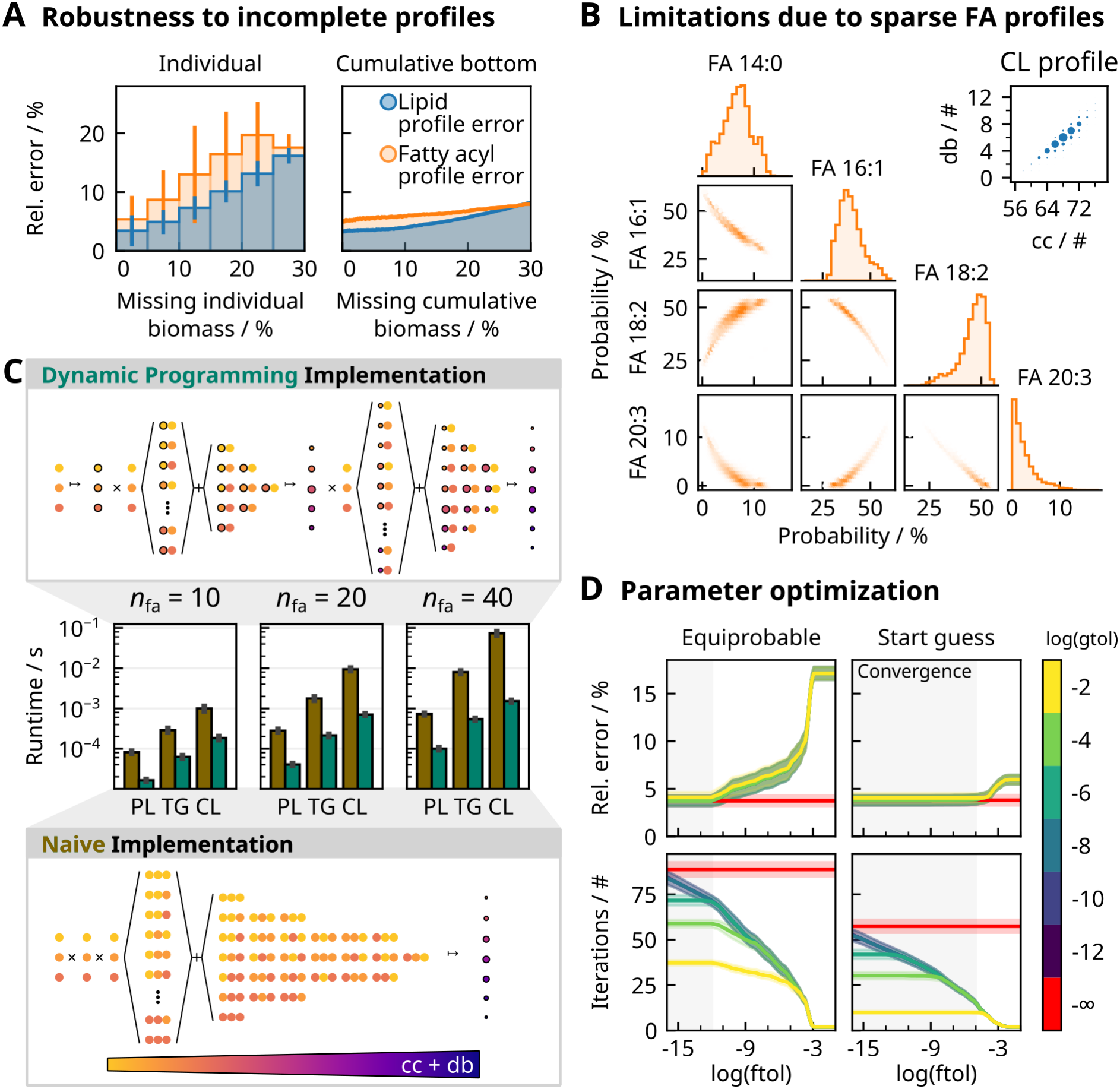
**A** Fatty Acylizer can tolerate missing lipid features. Missing important lipid species (left) deteriorates the fit quality more than missing the equivalent amount of biomass in the least abundant lipid species. **B** Reconstructed probabilities of fatty acyls (top 4 most abundant shown) are sensitive to uncertainty in lipid profiles in highly interdependent CL profiles with limited chain composition variation such as D. melanogaster. **C** The dynamic programming implementation of the combinatorial model is faster than a naive implementation by an order of magnitude. **D** Using equiprobable start profiles requires more stringent convergence criteria to avoid premature termination. Estimating start fatty acyl profiles reduces the required number of iterations, enables less stringent convergence criteria and does not deteriorate accuracy.

### Improving Fatty Acylizer performance through algorithm design, parameter initialization, and FA space selection

The mathematical model we introduced is rather simple but requires careful implementation due to the combinatorial nature of the problem. A naive implementation of the algorithm has an exponential run time scaling (𝒪 = *k* ⋅ *n^k^*) in the number of fatty acyls per lipid *k*, leading to long computation times and memory issues for lipids with *k* > 2. We were able to formulate an alternative algorithm using principles of dynamic programming (Nemhauser and Wolsey 1988). Instead of iterating over all 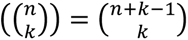 sized combinations of *n* FAs, we construct the probability tree bottom up with intermediate grouping to species level. Using this improved algorithm formulation, we were able to reduce the runtime for modeling a CL profile by more than an order of magnitude (Figure 5C). This compounds into a sizeable computational speed up for the optimization, over the course of which the model is evaluated several times per iteration to determine the gradient.

In addition to algorithmic improvements, biology-informed start FA profiles reduce computational costs by leading to faster and more robust convergence, especially if many FAs are included in the FA set (“curse of dimensionality”). For this, we implemented a simple FA profile estimator (Oemer et al. 2018) that symmetrically splits each lipid species, at sum species annotation, into preferentially even-chained FAs, i.e. CL (16:0)_2_(18:0)_2_ instead of CL (17:0)_4_ for CL 68:0 (for more detail see SI Algorithm 1).

We tested the effect of start FA profiles and convergence criteria on computational cost and accuracy of the reconstruction for the cell culture validation dataset D1. As intended, selecting biology-informed start FA profiles for optimization increased robustness and reduced computational costs. As a result, the biologically relevant minimum is reached after fewer iterations, allowing to select higher convergence criteria. Here, the accuracy gain of selecting lower *ftol* and *gtol* quickly levels off. In runs with equiprobable start FA profile, setting low *ftol* and *gtol* is necessary to avoid premature termination in shallow minimums rather than the biologically relevant minimum (Figure 5D). We also considered the convergences in mouse tissue data (dataset D3) to define optimal convergence parameters to balance computational performance and accuracy (Table 1). Importantly, for samples containing PUFA/HUFAs, i.e. brain tissue, the start FA profile estimate introduces a bias towards MUFAs/PUFAs (especially FA 18:2) that can often not be overcome and requires the user to turn off start profile estimation (SI Figure 6) or, alternatively, optimize locally using a custom start profile.

### Web-based implementation and applications of Fatty Acylizer

Fatty Acylizer is available at https://fatty-acylizer.lipid.at/ for free of charge online analyses, with source code provided through a linked GitHub repository for local use. The platform uses Goslin (Kopczynski et al. 2022) to parse lipid names and supports CL and other lipid classes, including datasets containing species with and without fatty acyl chain information. Users can select predefined or custom FA sets and adjust optimization parameters to suit their analysis. Compatibility with mzTab-M supports the exchange of quantitative lipidomics data and associated metadata (Hoffmann et al. 2019).

**Figure 6:**
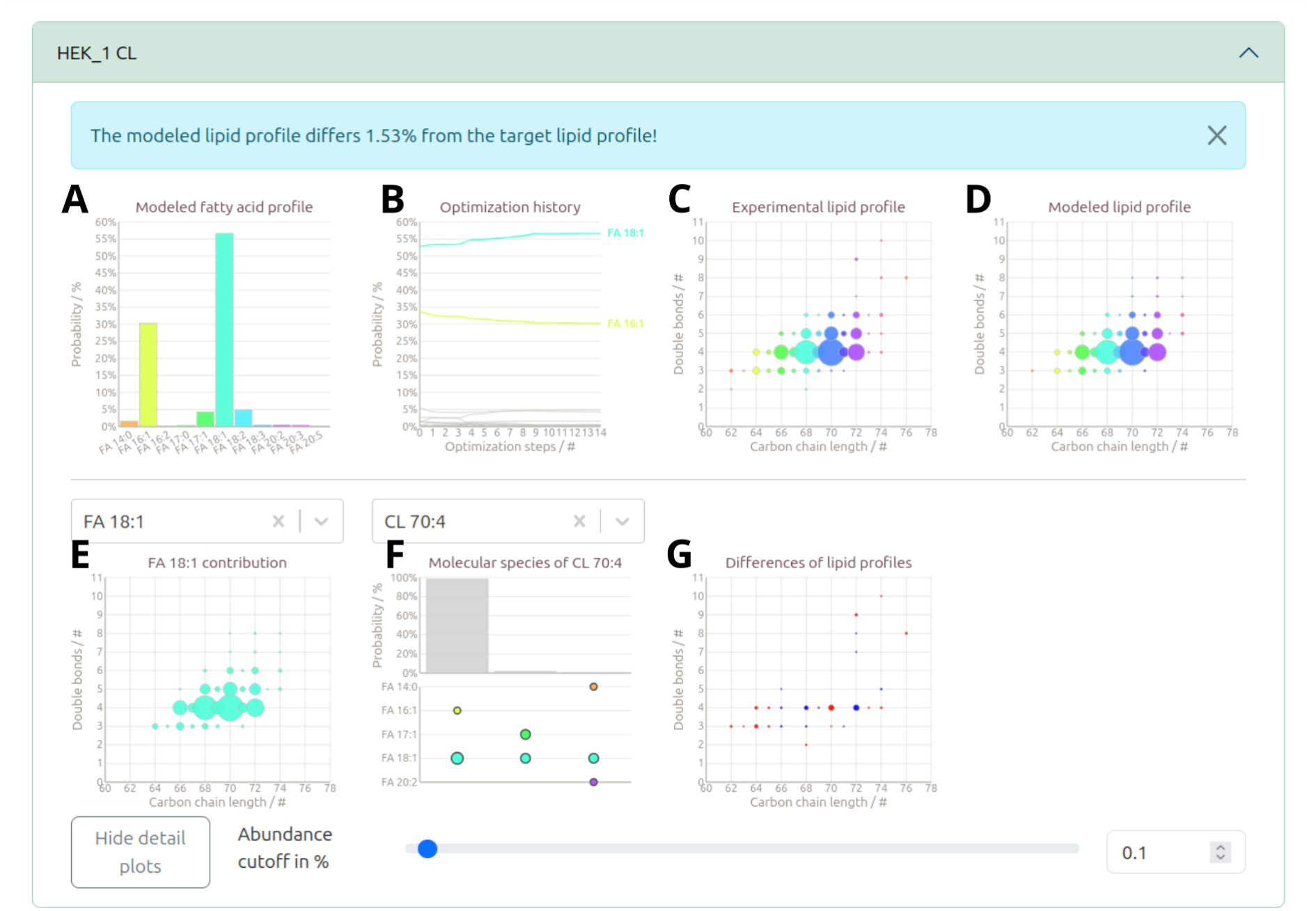
Screenshot of Fatty Acylizer web interface showing the results page. **A** A bar graph showing the reconstructed fatty aycl profile. **B** Fatty acyl profile during the optimization. **C** Experimental lipid profile as dot plot with sum of carbon atoms and double bonds of the lipid species as x- and y-coordinate, respectively. The abundance of the lipid species is encoded by the area of the dot. **D** Modeled lipid profile as dot plot. **E** Part of the lipid profile influenced by a selected FA. **F** Molecular species sub-composition of a selected lipid species. **G** Difference between measured and modeled lipid profile shown as dot plot. Lipid species that are over represented in the modeled profile are shown in blue, and under represented lipid species are shown in red. A range slider at the bottom controls the abundance cutoff for vizualisation.

Interactive plots allow users to explore reconstructed FA profiles, measured and modeled lipid profiles, and the most likely fatty acyl combinations underlying individual lipid species (Figure 6). Fatty acyl and lipid profile errors quantify fit quality, while warnings flag mismatches. Results are downloadable as reports, figures, and data files. Example datasets, written and video tutorials guide users through data preparation and analysis.

*Infobox 1: Fatty Acylizer supports several applications in lipidomics including:*

**Use Case 1: Phenotype discovery:** Reconstructing fatty acyl profiles can reveal changes in fatty acyl composition that are distributed across multiple lipid species and therefore difficult to recognize at the lipid species level. Proven deviations from the expected stochastic behavior are of high biological relevance.

**Use Case 2: Fatty acyl imputation:** For lipid species with unresolved fatty acyl composition, *Fatty Acylizer* is able to impute likely FA combinations and their predicted relative abundances, which can be used to increase the completeness of lipidomics datasets.

**Use Case 3: Data augmentation:** Reconstructing fatty acyl information can enrich published datasets that contain only sum compositions or limited structural detail. This allows integrating historical data into analysis workflows that require fatty acyl information.

**Use Case 4: Quality control: Analyte coverage:** *Fatty Acylizer* predicts which lipid species are expected from the reconstructed fatty acyl profile. If likely species are missing from datasets, users can use this information and check the raw data or analyte lists for signals that have an increased likelihood of being overlooked.

**Use Case 5: Quality control: Annotation plausibility:** Comparing experimentally assigned molecular species with modeled FA combinations can identify annotations that are inconsistent with the combinatorially inferred fatty acyl composition. Such discrepancies can guide annotation review and/or suggest biologically selective lipid assembly or remodeling.

**Use Case 6: Quality control: Quantification plausibility:** Comparing measured and modeled abundances can highlight lipid species with unexpectedly large over- or under-representation. These deviations can guide checks for peak integration or normalization problems or motivate investigation of biological regulation beyond the stochastic model.

**Figure 7:**
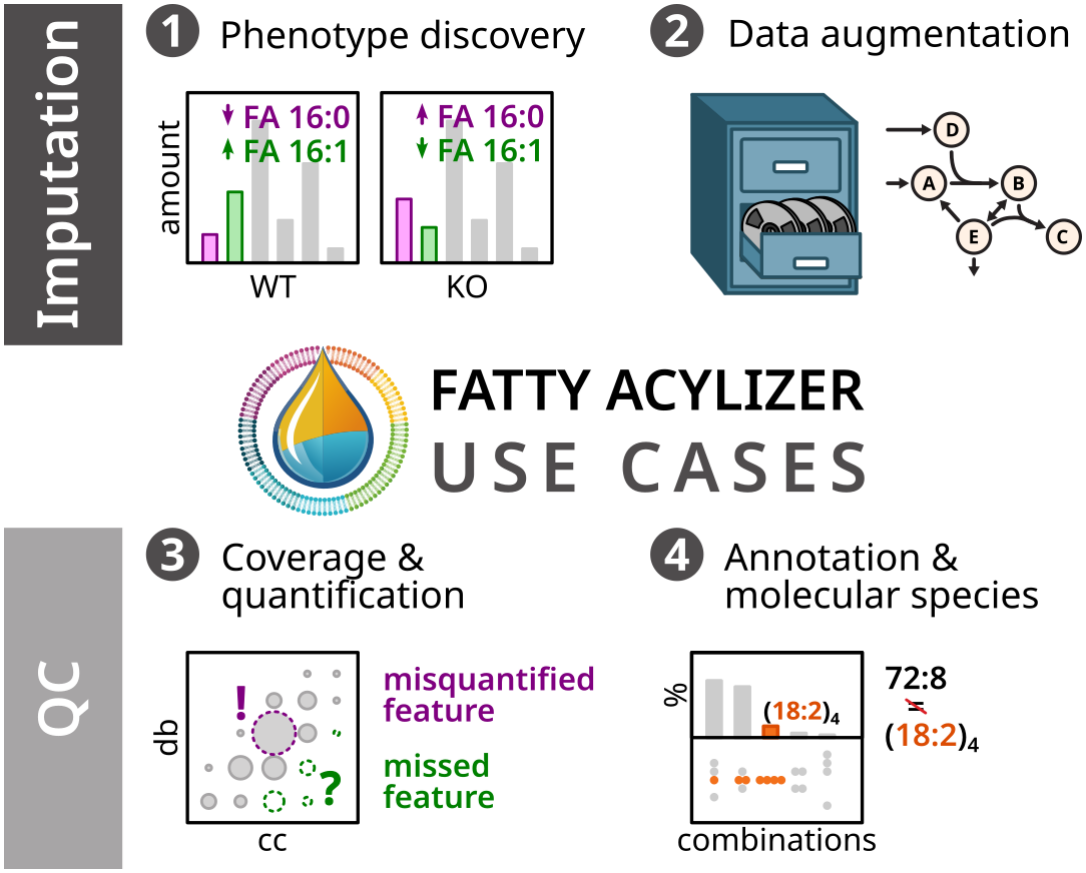
Fatty Acylizer use cases. **1** Phenotypes on a fatty acyl level remain undiscovered with only species level resolution. **2** Enhancing available data with fatty acyl information is necessary for developing models of lipid metabolism with side chain resolution. **3** Fatty Acylizer acts as an unbiased quality control system that can be used to check for feature list completeness (green), or potential quantification errors (purple). **4** Molecular lipid species can be predicted using model assumptions and used for validating annotations.

## Discussion

Molecular species within each lipid class are highly interdependent because they draw on shared cellular fatty acid/acyl pools. Thus, beyond dependencies arising from biological, biosynthetic, and analytical processes, lipid species are also individually coupled through their respective selection of fatty acids as side chains. Although these interdependencies have complex implications for the effective number of degrees of freedom in the system, they also provide a powerful basis for deconvoluting underlying structural patterns. The here presented *Fatty Acylizer* approach exploits these relationships to reconstruct fatty acyl profiles and predict lipid molecular species without the prior requirement of detailed structural information on individual lipids.

This capability is important, since the plasticity of the lipidome complicates the mechanistic interpretation of changes in individual lipid species. Extensive lipid remodeling occurs in response to dietary fatty acid availability (Tol et al. 2025), transitions between metabolic states (Marks et al. 2015) and environmental conditions (Burgos et al. 2011). Such changes reflect intertwined contributions from acyl substrate availability, enzyme activity, and substrate selectivity. For example, mammalian membranes undergo compensatory remodeling following dietary lipid perturbations (Levental et al. 2020; Oemer et al. 2021, 2022), while plant acyltransferases can exhibit temperature-dependent substrate preferences (Klińska et al. 2021). Thus, reconstructing underlying fatty acyl profiles from lipidomics data provides a highly informative baseline for distinguishing shifts in overall substrate availability from additional, potentially selective alterations in lipid metabolism.

*Fatty Acylizer* successfully reconstructs fatty acyl profiles of CLs that were resolved only at the species level using a combinatorial side chain model and constrained optimization (see Figure 2). The model assumes that all four acyl positions draw independently from the same fatty acyl pool (see Figure 5C), without any preferential fatty acid pairings. In that, this approach builds on earlier models linking CL composition to acyl donor profiles and selective remodeling (Zhang et al. 2011), as well as artificial neural network models combining preferential phospholipid acyl contributions to combinatorial CL assembly (Oemer et al. 2020). The scope of *Fatty Acylizer* can be extended to other lipid classes in which the combinatorial assumptions have been validated. In this regard, the highly diverse class of TAG represents a promising application (Cabruja et al. 2021; Wang et al. 2020). An implementation for PL would require accounting for sn-1/sn-2 preferences (Hishikawa et al. 2008). However, for these lipids, measured acyl chain information is more frequently readily accessible, which may limit the added value of their computational reconstruction.

We validated *Fatty Acylizer* by solving CL patterns across various cell culture settings and model organisms derived from published datasets (Oemer et al. 2018, 2022, 2020, 2021). Overall, the approach showed excellent performance for CL profiles of cultivated cells, including those challenged fatty acid supplementation and or by knock-out of tafazzin function (Figure 2; SI Figure 1). Also, for the more diverse CL profiles of native mammalian tissues, *Fatty Acylizer* was able to accurately reconstruct the underlying fatty acyl profiles (Figure 3). In line with literature knowledge, no additional specificity mechanisms were needed to accurately model different tissues and organisms, suggesting tafazzin functions as an executor of CL tissue specificity rather than generating it, which is in line with previous reports (Schlame et al. 2012, 2017; Oemer et al. 2022).

The computational efficiency of *Fatty Acylizer* was optimized to address the increasing modeling complexity as the number of possible acyl chain combinations grows exponentially with the number of acyl positions (Zhang et al. 2011). A dynamic programming formulation (Nemhauser and Wolsey 1988) accelerated computation by orders of magnitude, while estimated initial fatty acyl profiles reduced optimization costs without compromising reconstruction accuracy for most samples (Figure 5; SI Figure 2). Restricting the candidate fatty acid set to biologically plausible species appropriate for the model further improved efficiency. Together, these measures enable a user-friendly web interface for the lipidomics community (https://fatty-acylizer.lipid.at) at manageable computational cost. The full source code is also available as the open-source Python package “fatty-acylizer” (https://pypi.org/project/fatty-acylizer/), facilitating integration into existing analysis pipelines.

Several limitations should be considered when applying *Fatty Acylizer*: Modeling results depend on raw data quality and *Fatty Acylizer* cannot compensate for incomplete lipid coverage or inaccurate identification and quantification. The selection of inappropriate modeling parameter settings can lead to convergence at local minima that do not necessarily reflect the underlying biology (see SI Figure 6). The choice of candidate fatty acids is equally important, because the algorithm identifies the best-fitting solution within the specified fatty acid space. While *Fatty Acylizer* flags excessive residual errors, this cannot prevent biologically implausible reconstructions arising from unsuitable candidate sets. Conversely, very large fatty acid sets can introduce combinatorial bias when different side chain combinations yield mathematically equivalent solutions, as illustrated by our MCMC simulations (SI Figure 4). Therefore, domain knowledge of available fatty acids and their expected abundances is important for selecting the relevant fatty acyl space and evaluating reconstructed profiles.

The performance of Fatty Acylizer with incomplete or error-rich CL profiles (Figure 5A, B; SI Figure 3) enables its use as a potent quality control instrument. During data review, comparing measured lipid profiles with species distributions predicted from reconstructed fatty acyl patterns allows to efficiently flag potentially missing species (Use Case 4), test whether assigned molecular species are compatible with the inferred fatty acyl composition (Use Case 5), and assess whether reported abundances are consistent with the stochastic nature of CL acyl chain remodeling (Use Case 6). Persistent deviations that cannot be explained by measurement or data analysis errors are of particular interest, as they may reveal biological departures from known metabolic routes and point to previously unrecognized mechanisms of lipid regulation (Use Case 1). Because *Fatty Acylizer* does not require comprehensive fragment spectra, this approach can also be particularly useful when sample availability, sensitivity, or instrumental capabilities limit structural characterization (Use Cases 2 and 3). Furthermore, by harmonizing data structures via molecular species imputation, *Fatty Acylizer* can support data integration for metabolic modeling approaches by providing a common level of lipid species information across datasets.

In summary, *Fatty Acylizer* provides an easily accessible framework for extracting structural information from lipidomics data and assessing its consistency with combinatorial lipid remodeling. Its ability to distinguish expected species patterns from unexplained deviations supports multiple data quality assessment strategies and opens new opportunities to uncover mechanisms governing lipid diversity and its regulation.

## Author Contribution

JK: Conceptualization, Data curation, Formal analysis, Methodology, Resources, Software, Validation, Visualization, Writing -Original Draft, Writing -Review & Editing; YW: Data curation, Resources, Validation, Writing -Review & Editing; NH: Resources, Writing -Review & Editing; MAK: Conceptualization, Funding acquisition, Methodology, Supervision, Writing -Original Draft, Writing -Review & Editing;

