## Supplementary Information for "Fatty Acylizer: Combinatorial modeling deciphers fatty acyl patterns underlying lipid profiles"

*Algorithm 1: Splitting algorithm used to obtain a start FA profile estimate.*

```python
def split(n: int, parts: int, force_even: bool = True) -> list[int]:
    """Splits up the number n into parts."""
    avg = n // parts
    rem = int(n % parts)
    if not force_even:
        return [avg] * (parts - rem) + [avg + 1] * rem

    if rem:
        sub = int(avg - avg % 2)
        return [
            sub,
            *split(
                n - sub,
                parts - 1,
                force_even=force_even,
            ),
        ]

    half = (parts - rem) // 2
    final_rem = int((parts - rem) % 2)
    return [avg - avg % 2] * half + [avg] * final_rem + [avg + avg % 2]
* half
```

*SI Table 1: Datasets used for validating Fatty Acylizer.*

| Dataset | Lipids | Fatty acid information source | Sample type | Samples | Source |
| --- | --- | --- | --- | --- | --- |
| ***D1*** | CL | Modeling on fragment spectra | Cell culture | A431<br>A549<br>CHO-K1<br>CaCo2<br>DLD1<br>HEK<br>HL60<br>HeLa<br>Jurkat<br>K562<br>MCF7<br>Molt4<br>SH-SY5Y<br>SK-Hekp1 | (Oemer et al. 2018) |

| | | | | | |
|---|---|---|---|---|---|
| | | | | SK-N-SH<br>T24<br>THP-1<br>U937 | |
| ***D2*** | CL | Modeling on fragment spectra | Cell culture, fatty acid supplemented | HEK293<br>HEK293ΔTAZ | (Oemer et al. 2022) |
| ***D3*** | CL | Modeling on fragment spectra | Model organisms | *S. scrofa* (liver, heart, brain)<br>*M. musculus* (liver, heart, cerebrum, cerebellum)<br>*D. rerio* (head, body, 3dy+, tail)<br>*D. melanogaster* (female, male)<br>*A. fumigatus* (-Fe, +Fe)<br>*S. cerevisiae* (OD=5.9, OD=1.5, OD=4.2)<br>*D. discoideum*<br>*O. sativa*<br>*A. thaliana* (leaf, seeds)<br>*E. coli* (LB, M9)<br>*P. putida*<br>*B. drentensis*<br>*M. luteus* | (Oemer et al. 2018) |
| ***D4*** | CL | Modeling on fragment spectra | Cell culture, fatty acid supplemented | HEK293 | (Oemer et al. 2020) |
| ***D5*** | CL | Modeling on fragment spectra | Cell culture, fatty acid supplemented | HeLa | (Oemer et al. 2021) |
| ***D6*** | CL | Modeling on fragment spectra | *M. musculus* | Adrenal Gland<br>Bladder<br>Cerebellum | (Oemer et al. 2020) |

Cerebrum
Colon
Duodenum
Heart
Kidney
Liver
Lung
Ovary
Pancreas
Skeletal muscle
Spleen
Testis

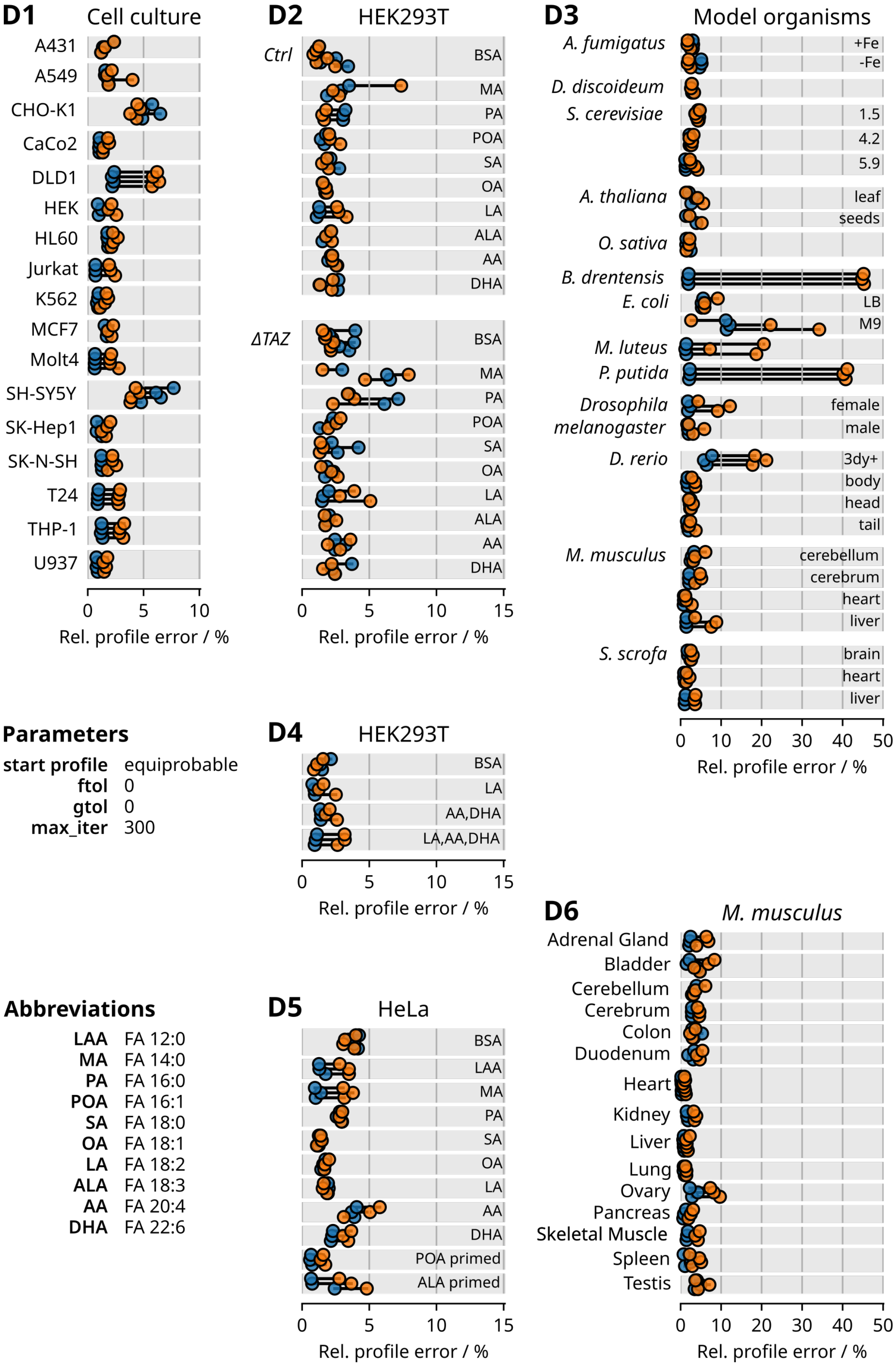


*SI Figure 1: Validation performance across all datasets and samples using equiprobable start profiles.*

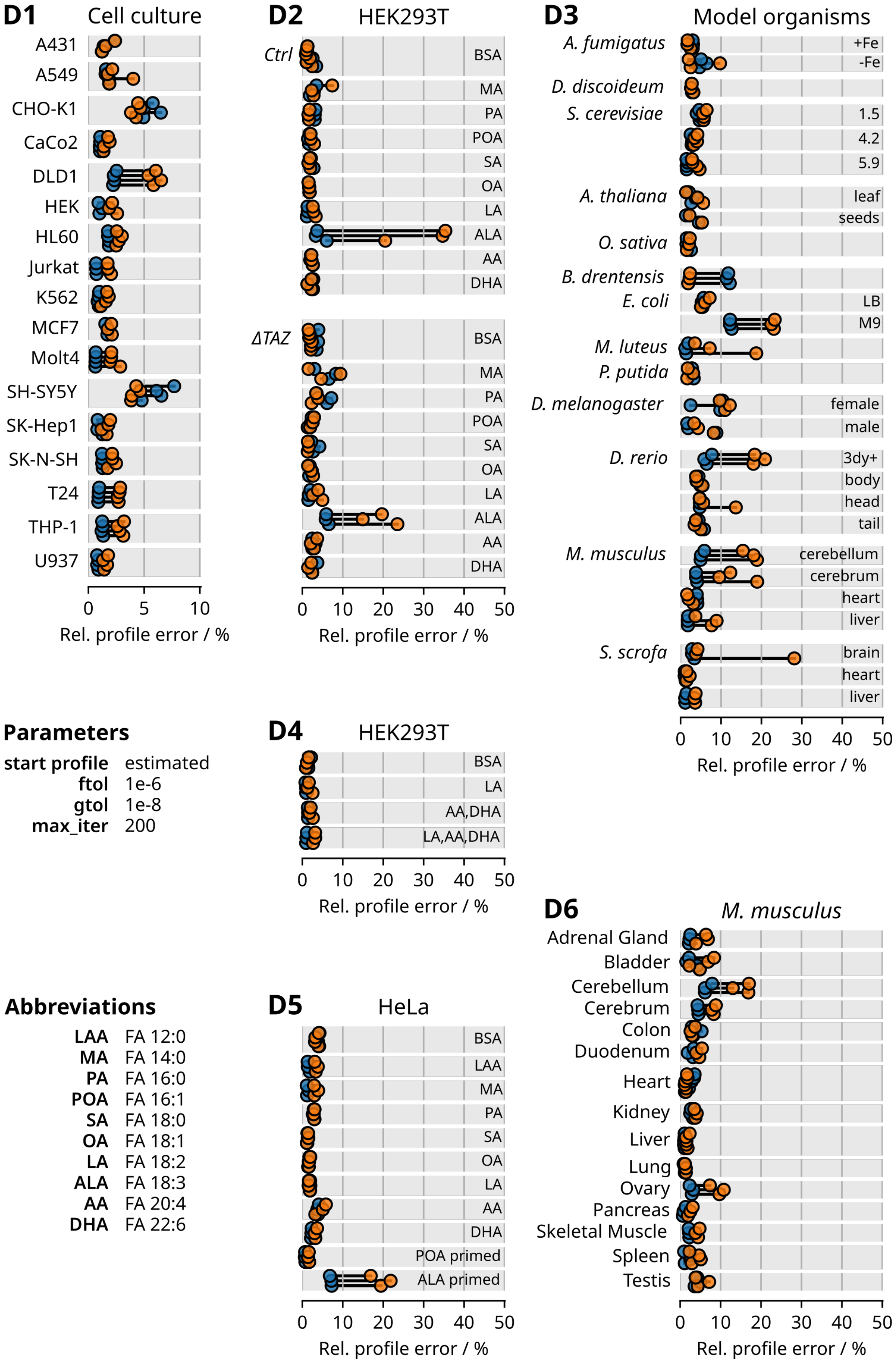


*SI Figure 2: Validation performance across all datasets and samples using estimated start profiles.*

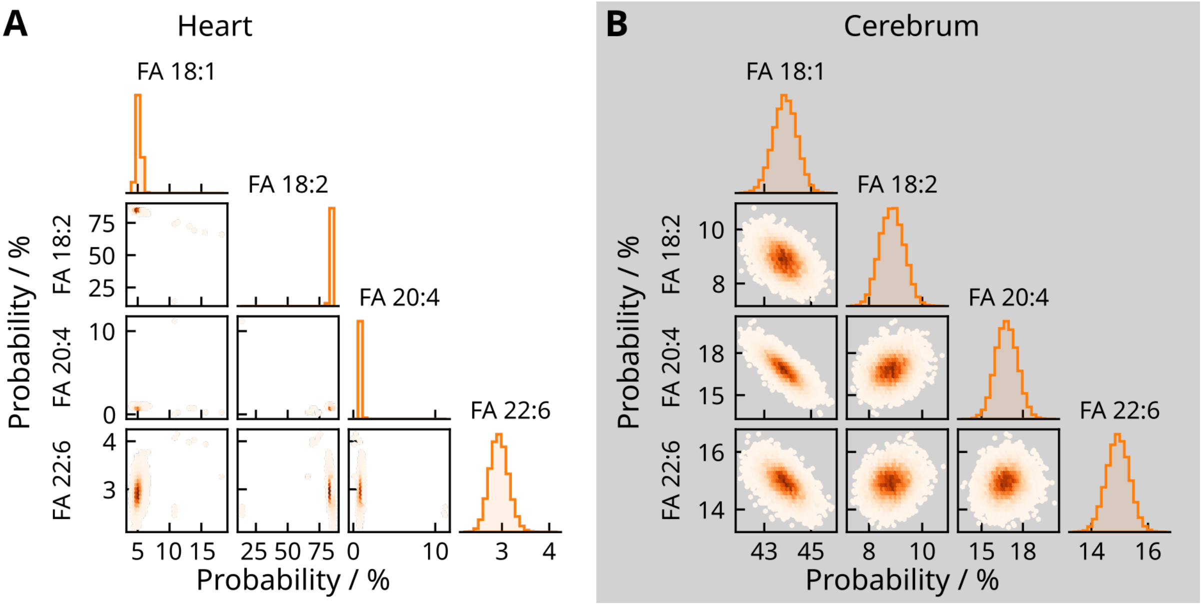


*SI Figure 3: Variability of reconstructed fatty acyl profiles for M. musculus **A** heart and **B** cerebrum. 10000 synthetic lipid profiles were simulated with a CV of 5% by adding Gaussian noise to the raw areas of the measured lipid profiles ($n = 3$ each).*

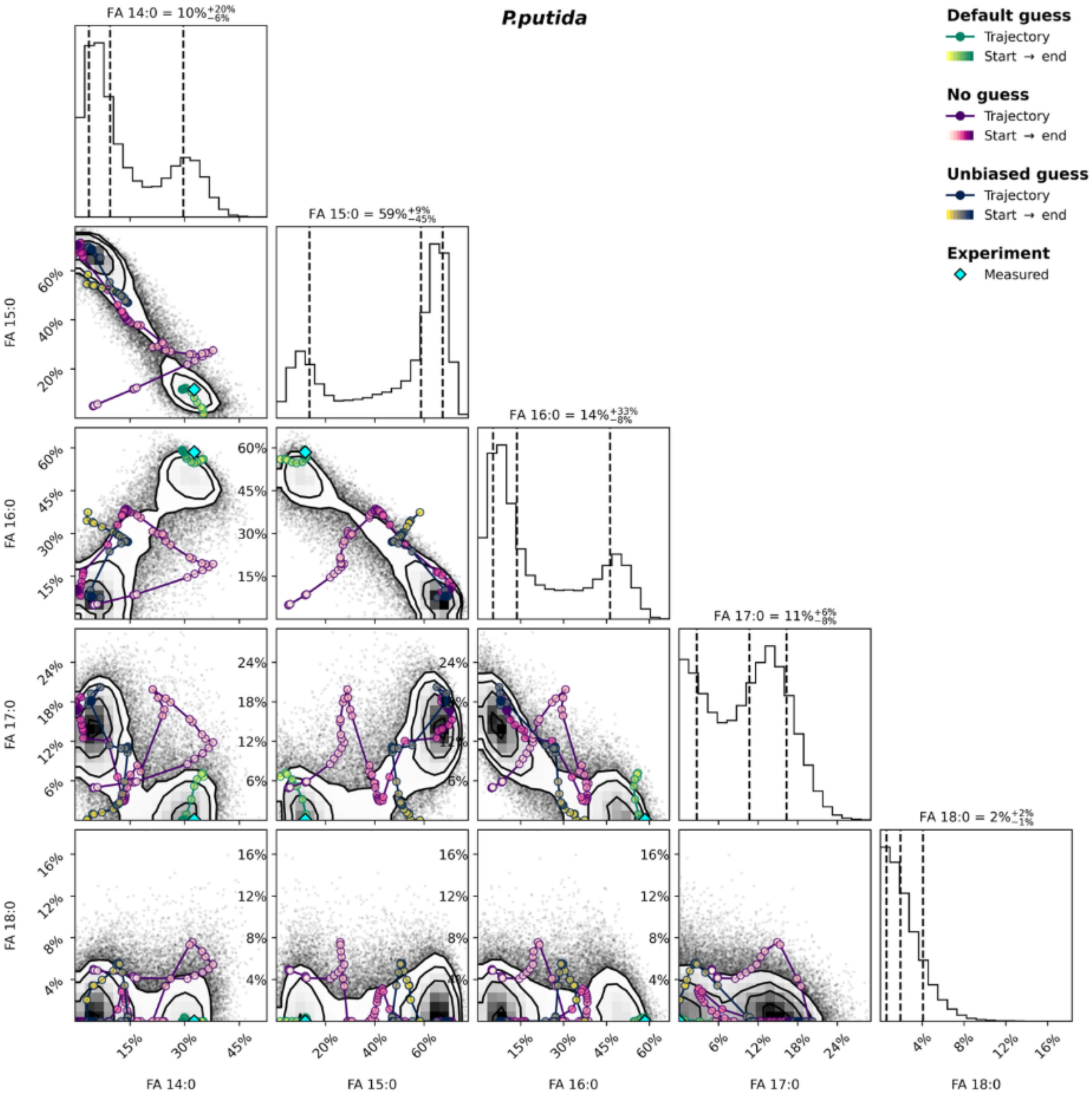



*SI Figure 4: MCMC-simulation for a P. putida sample and corresponding optimization trajectories. The start conditions for the optimization were derived using the default start guess (green), no start guess (purple) and start guess without preference for even chains (blue). The experimental profile is highlighted as a cyan diamond.*

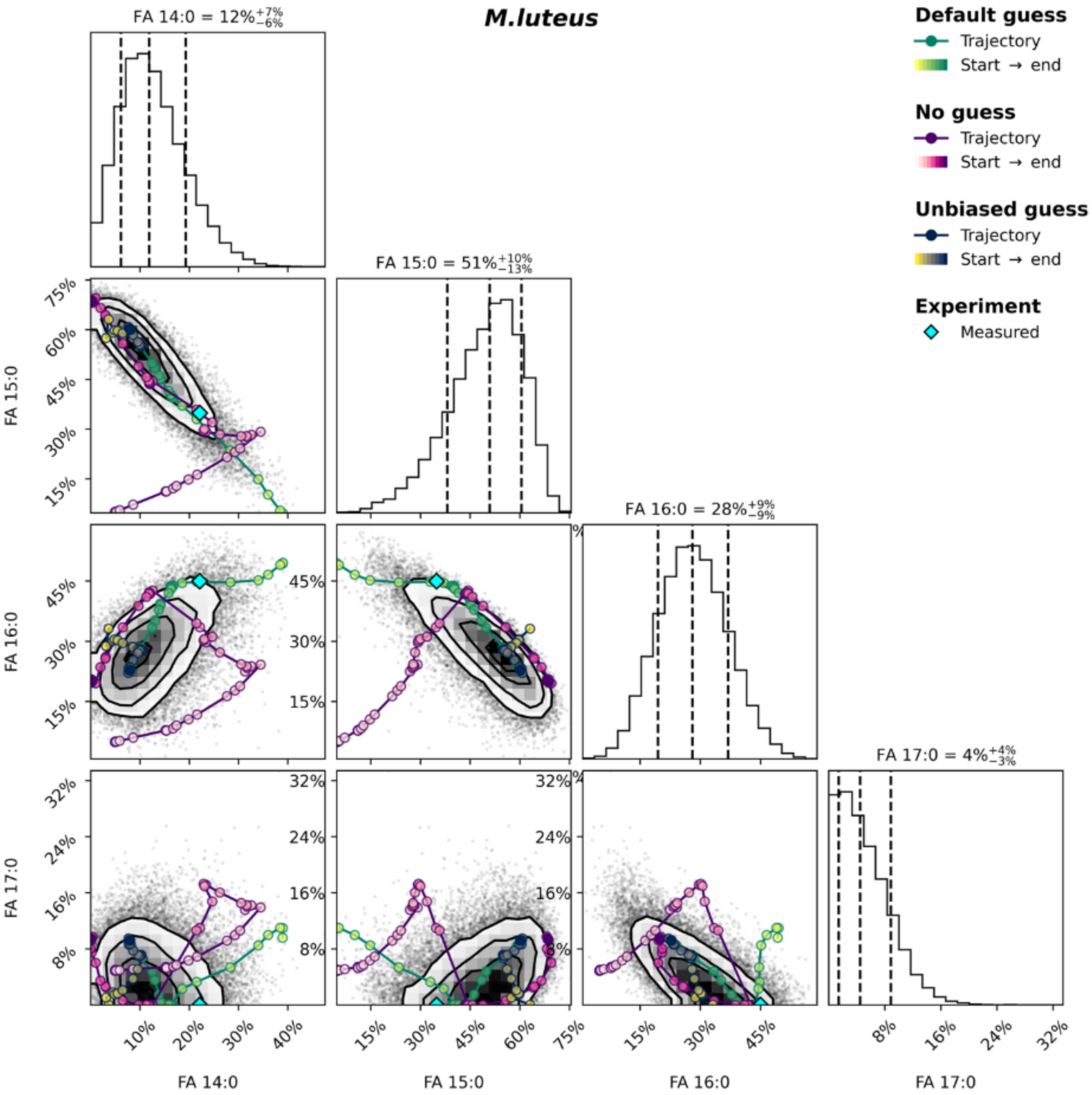


*SI Figure 5: MCMC-simulation for a M. luteus sample and corresponding optimization trajectories. The start conditions for the optimization were derived using the default start guess (green), no start guess (purple) and start guess without preference for even chains (blue). The experimental profile is highlighted as a cyan diamond.*

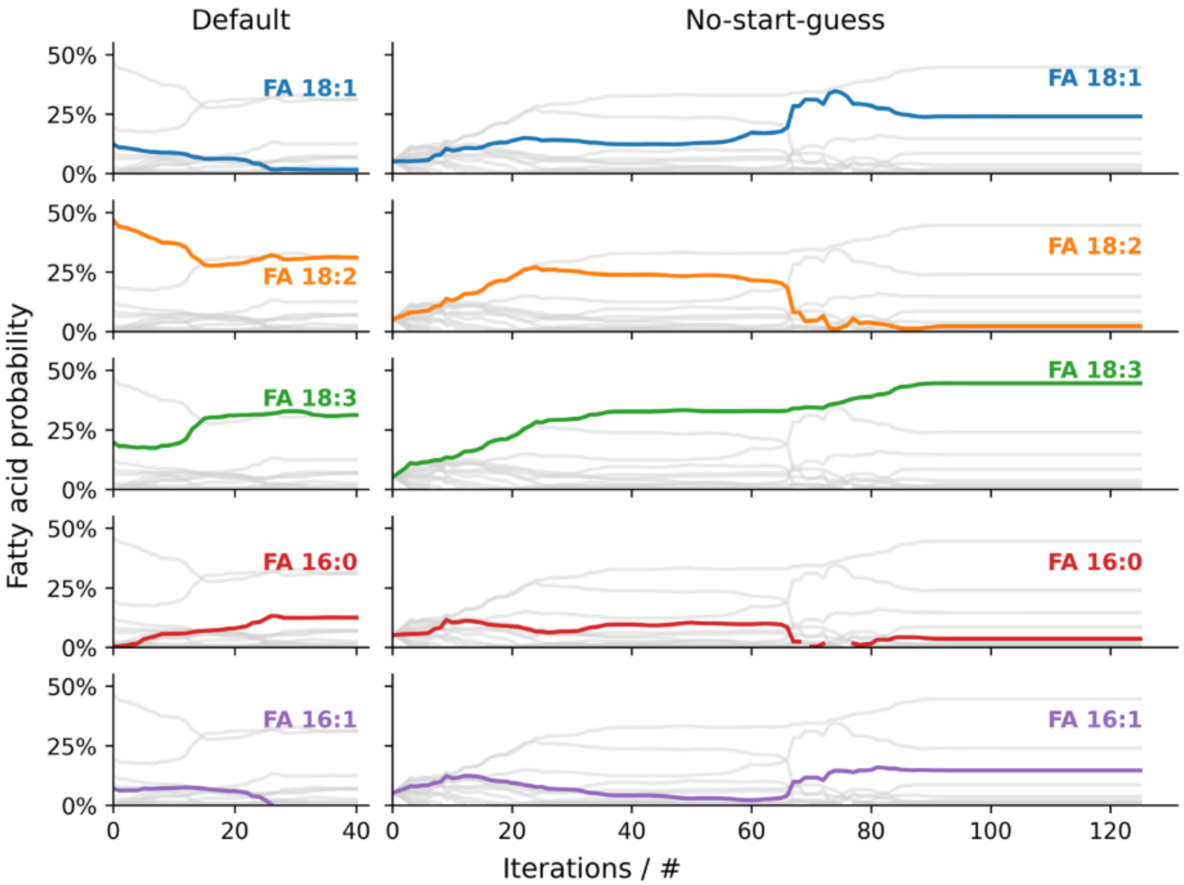


*SI Figure 6: Fatty acid profiles over the course of the optimization for FA 18:3 supplemented HEK sample with different start conditions. The default optimization cannot reduce the FA 18:2 content and increase the FA 18:1 without increasing the objective function.*

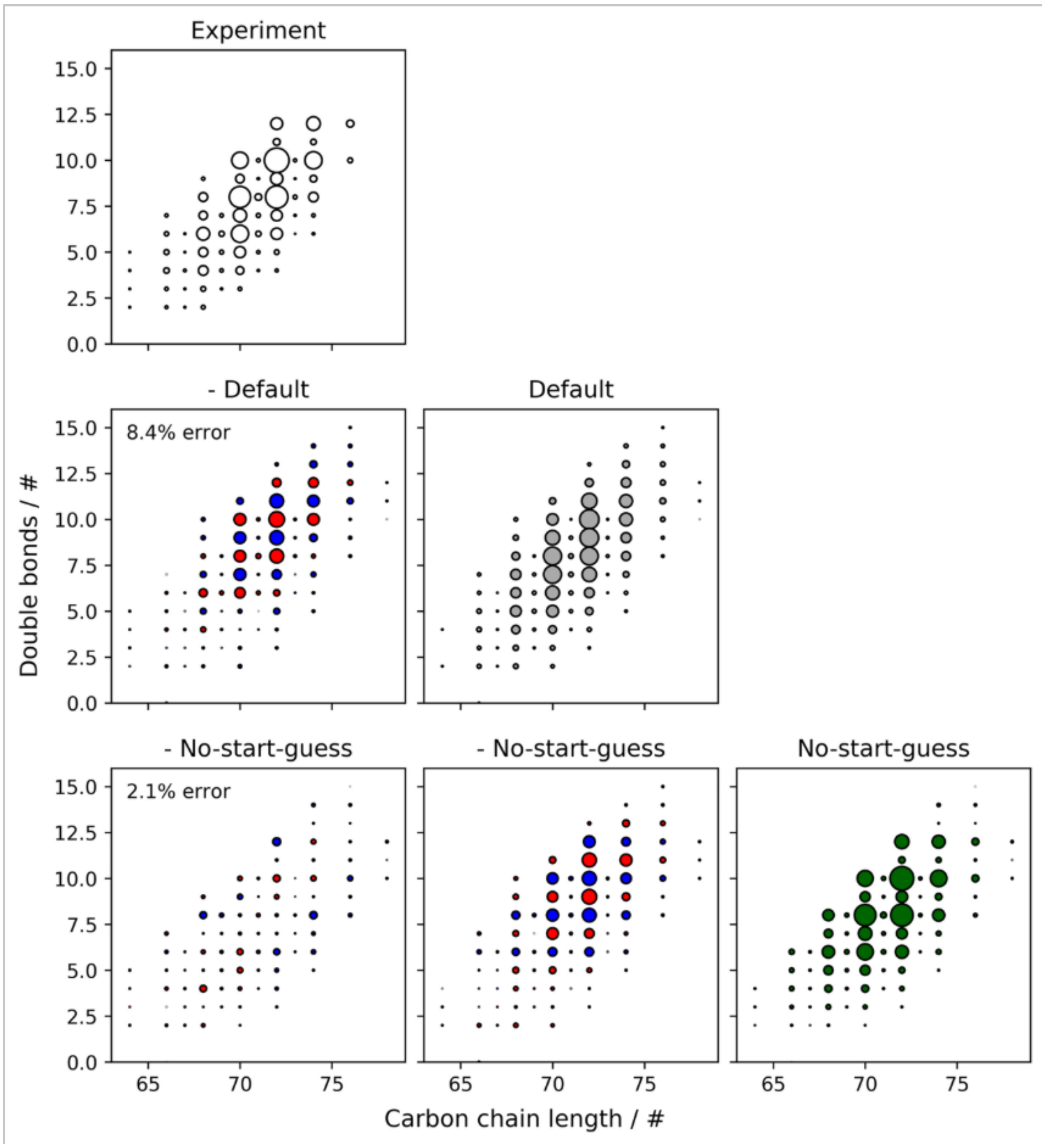


*SI Figure 7: Lipid profiles (diagonal) and difference profiles (off diagonal) for FA 18:3 supplemented HEK sample highlight convergence issues for the default optimization run.*

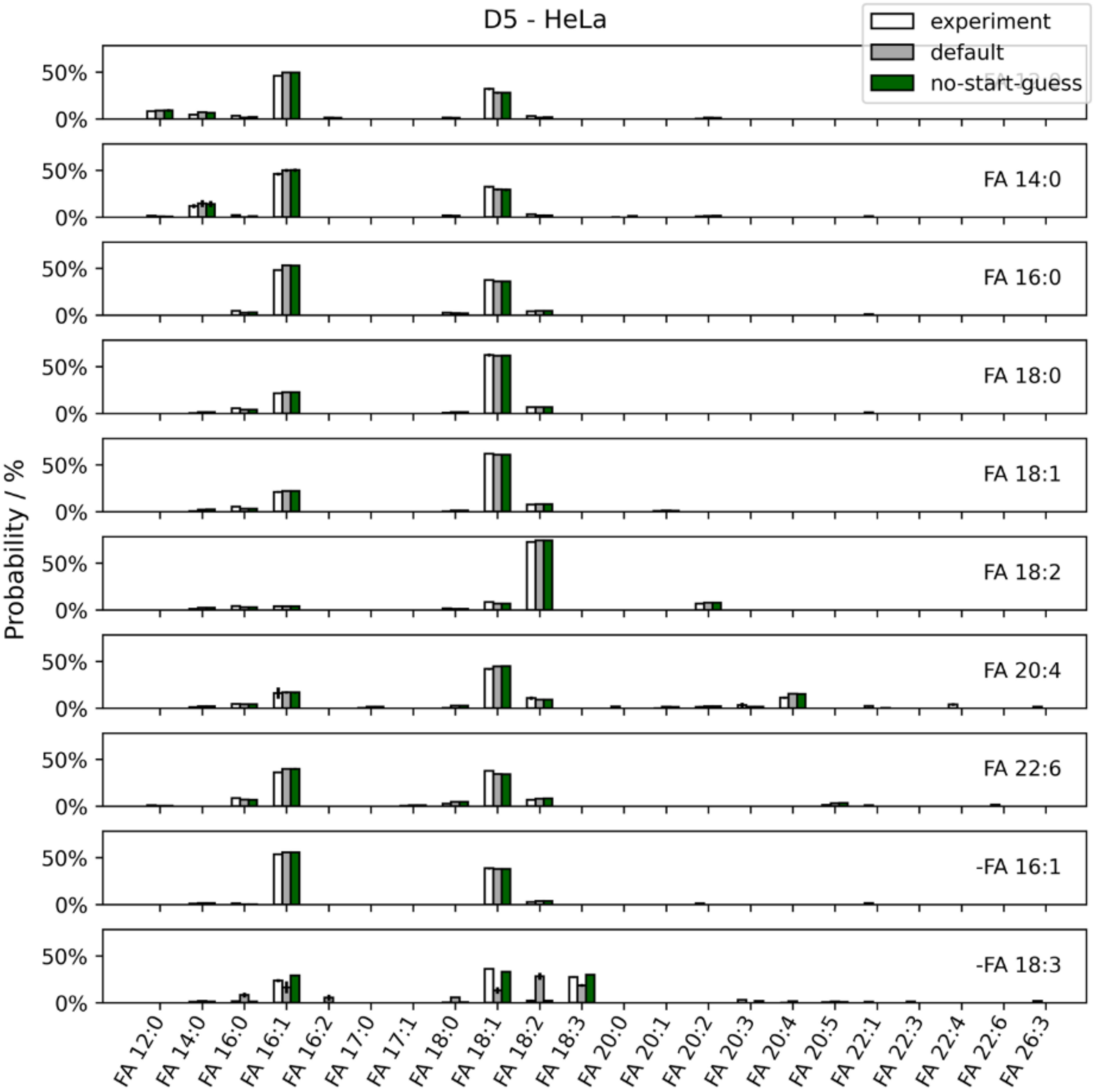


*SI Figure 8: Fatty acid profiles of data set D5. Bars represent the mean of the sample with error bars indicating the 95% confidence interval. There are 3 measured samples for every supplementation.*

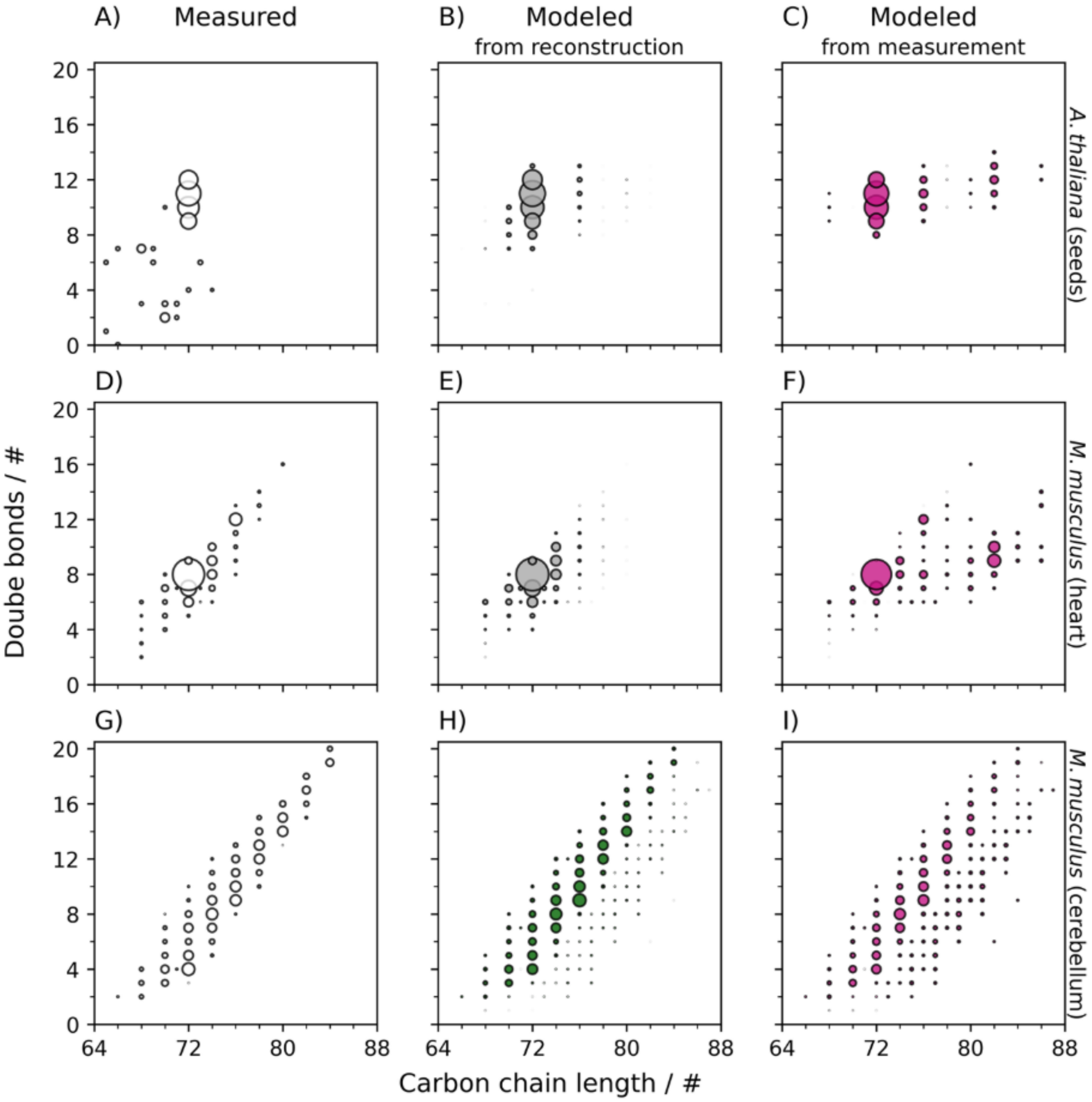


*SI Figure 9: Reverse-modeled lipid profiles of A. thaliana (A-C), M. musculus heart (D-F), and M. musculus cerebellum (G-I). The reverse modeled lipid profiles were obtained by creating a stochastic lipid profile from the measured fatty acid profiles using the mathematical model. Several measured but low abundant lipid species of the Arabidopsis sample cannot be stochastically formed from the measured lipid profile. In all three samples, not all theoretically possible lipid species from the available fatty acyls were measured. B), and E) were obtained using default parameters, while H) used no start guess.*
